# Leukocyte content accounts for most microRNA–immune associations in cutaneous melanoma: a confounder-adjusted reassessment

**DOI:** 10.64898/2026.11.26.769493

**Authors:** Cecilia Frecha, Alejandro Escamilla, Guillermo Paz, Felipe Vaca, Miguel Berciano, Javier Oliver

**Author notes:** These authors contributed equally to this work (Cecilia Frecha, Alejandro Escamilla, Miguel Berciano, Javier Oliver). Corresponding authors. (JO); (FV).

## Abstract

Loss of antigen presentation allows tumours to escape T cells and resist immune checkpoint blockade. In melanoma cell lines, several microRNAs repress genes of the antigen-presentation machinery, and many microRNAs have been proposed as immune biomarkers in melanoma tissue. Most tissue evidence comes from bulk biopsies, in which both microRNA profiles and immune-gene expression depend on the immune-cell content of the sample. Following a pre-specified analysis plan, we regressed five immune-module scores on 662 mature microRNAs in 431 melanomas from The Cancer Genome Atlas (3,310 tests), with and without adjustment for tumour purity, leukocyte content, interferon tone and clinical covariates. We labelled each microRNA by its likely cell of origin, required target-level evidence for candidates, re-tested nine published microRNA sets, and examined the antigen-presentation programme in four skin-cancer single-cell datasets, three checkpoint-blockade cohorts (155 patients) and survival data. Of 1,334 associations significant before adjustment, 82.5% were lost after it, and 188 emerged only after it. Only 20 of the 127 microRNAs associated with antigen presentation after adjustment were labelled tumour-intrinsic, and none met the target-level criterion. The closest candidate, miR-361-5p (myeloid-suppression module), failed only a multiple-testing correction added after the target-level results were known. Published sets were enriched among unadjusted antigen-presentation associations (odds ratio 3.32) but not among adjusted ones (1.02), and lost significance as often as other microRNAs (83.3% versus 85.8%). In single-cell data, non-malignant cells expressed the antigen-presentation programme more strongly than malignant cells in 19 of 20 contrasts. A higher antigen-presentation score predicted longer survival after adjustment for composition (hazard ratio 0.69) but not for interferon tone (0.86), and the immunotherapy cohorts were uninformative. In melanoma tissue, most microRNA–immune associations reflect the immune-cell content of the biopsy. Showing that microRNAs control antigen presentation in tumour cells will require compartment-resolved measurements and adequately powered target-level tests.

**Author summary:** Small RNA molecules called microRNAs can switch off genes that tumour cells need to display protein fragments to the immune system. Experiments in melanoma cells show this, and many studies of patient biopsies report microRNAs that rise or fall with immune activity. A biopsy, however, mixes cancer cells with immune cells, and immune cells both carry their own microRNAs and express antigen-presentation genes strongly. We therefore asked how many of these microRNA–immune links remain once we account for how much immune tissue each biopsy contains. In public data from 431 melanomas, more than four in five links disappeared, published microRNA signatures lost their links as often as any other microRNA, and no microRNA passed our pre-specified tests for acting inside tumour cells. Single-cell data showed that antigen-presentation genes are expressed mainly by immune cells rather than by melanoma cells. Our results do not rule out microRNA control of antigen presentation in tumours, but they show that bulk-tissue correlations cannot demonstrate it. We describe the measurements and statistical checks that future studies need, and we share our code and full results.

## Introduction

One of the best-established ways in which tumours escape T-cell recognition is by losing the ability to present antigen. In melanoma, this loss often has a genetic basis: somatic alterations in *B2M* (encoding β2-microglobulin), the HLA class I genes, *TAP1/2* or their transactivator *NLRC5* are recurrent and have been associated with both primary and acquired resistance to immune checkpoint blockade (ICB) [1–4]. Reduced expression of the same genes without a coding mutation is, however, equally common [5,6]. A meta-analysis across tumour types associated deregulation of the antigen-presentation machinery (APM) with worse response to checkpoint inhibitors [5].

Whether APM loss is of genetic or regulatory cause is important for treatment. While a deleted *B2M* allele cannot be restored, silencing that leaves the DNA sequence intact can be reversed: targeted demethylation of *NLRC5*, for instance, restores HLA class I expression and tumour immunogenicity [7]. MicroRNAs (miRNAs) are one proposed mechanism of such reversible silencing. In melanoma cell lines, individual miRNAs repress *TAP1* directly [8,9], and miR-155-5p, unusually, raises tapasin and HLA class I surface expression by binding a silencer element in the tapasin 3′ untranslated region [10]. The chromosome 19-miRNA cluster has also been reported to reduce T-cell killing of melanoma cells [11]. Alongside these mechanistic studies, a larger descriptive literature reports miRNAs and their signatures that correlate with immune infiltration, immune-evasion programmes or ICB outcome in melanoma tissue and plasma [12–20], and several reviews now present miRNAs as an emerging class of immunotherapy biomarkers [21–25]. Whether the regulation seen in cell lines also operates in patients’ tumours, where it could offer a reversible point of intervention, has not been established.

Tissue studies face a specific difficulty in answering that question. A melanoma biopsy is a mixture of tumour, immune and stromal cells, and both the miRNA profile and immune-gene scores are averages over that mixture. Leukocytes express high levels of HLA class I genes, professional antigen-presenting cells also express class II genes, and each cell type carries its own miRNA repertoire. A leukocyte-rich biopsy will therefore show a high APM score and a different miRNA profile from a leukocyte-poor biopsy, even if no miRNA is acting on the APM of the tumour cell. Tumour purity and immune content are also known to drive covariation in bulk expression data [26–28], part of the miRNA signal in tumour tissue comes from stromal and immune cells [29–31], and deconvolution and surrogate-variable methods were developed to deal with this problem [32–34]. Without such adjustment, miRNAs made mainly by leukocytes will appear to track immune activity, whereas miRNAs made mainly by tumour cells will appear to oppose it. Nevertheless, adjustment for composition is uncommon in the melanoma miRNA literature.

Here, we measured how much of the miRNA–immune signal in melanoma tissue survives adjustment for composition, and whether the melanoma cell could plausibly be its source. We tested the full miRNA repertoire of The Cancer Genome Atlas skin cutaneous melanoma cohort (TCGA-SKCM) against five immune modules, with the APM as the primary endpoint, assigned each miRNA a likely cell of origin and re-examined published melanoma miRNA signatures under the same models. We then asked where the APM programme is expressed, using single-cell data, and whether it carries clinical information, using immunotherapy and survival cohorts. Because a null result was a real possibility, we fixed a statistical analysis plan before computing any association [35,36]. The plan defined the criteria a candidate miRNA had to meet and how each possible outcome would be reported (S1 Text). Our results quantify how much of the published miRNA–immune signal in melanoma is attributable to the cellular composition of the biopsy, and what remains once it is accounted for.

## Results

### Study overview

We analysed public data in four layers (Fig 1). In the discovery cohort, TCGA-SKCM (n = 431), we regressed five immune-module scores fixed in advance, with the APM module as the primary endpoint, on 662 mature miRNAs under three models: unadjusted, composition-only (tumour purity and leukocyte content) and adjusted (adding interferon (IFN) tone, age, sex, stage, sample type and plate). Associations were called significant at a false discovery rate (FDR) <5%. An association significant only before adjustment was called lost, one significant only after adjustment emergent, and the proportion of unadjusted associations lost attrition. We labelled each miRNA by its likely cell of origin (Fig 2), required target-level evidence for any candidate regulator and re-tested published melanoma miRNA signatures. We then localised the APM programme in single-cell data and tested its clinical relevance in immunotherapy and survival cohorts. All criteria were fixed in a statistical analysis plan before any association was computed (S1 Text; see Materials and methods).

**Fig 1.**
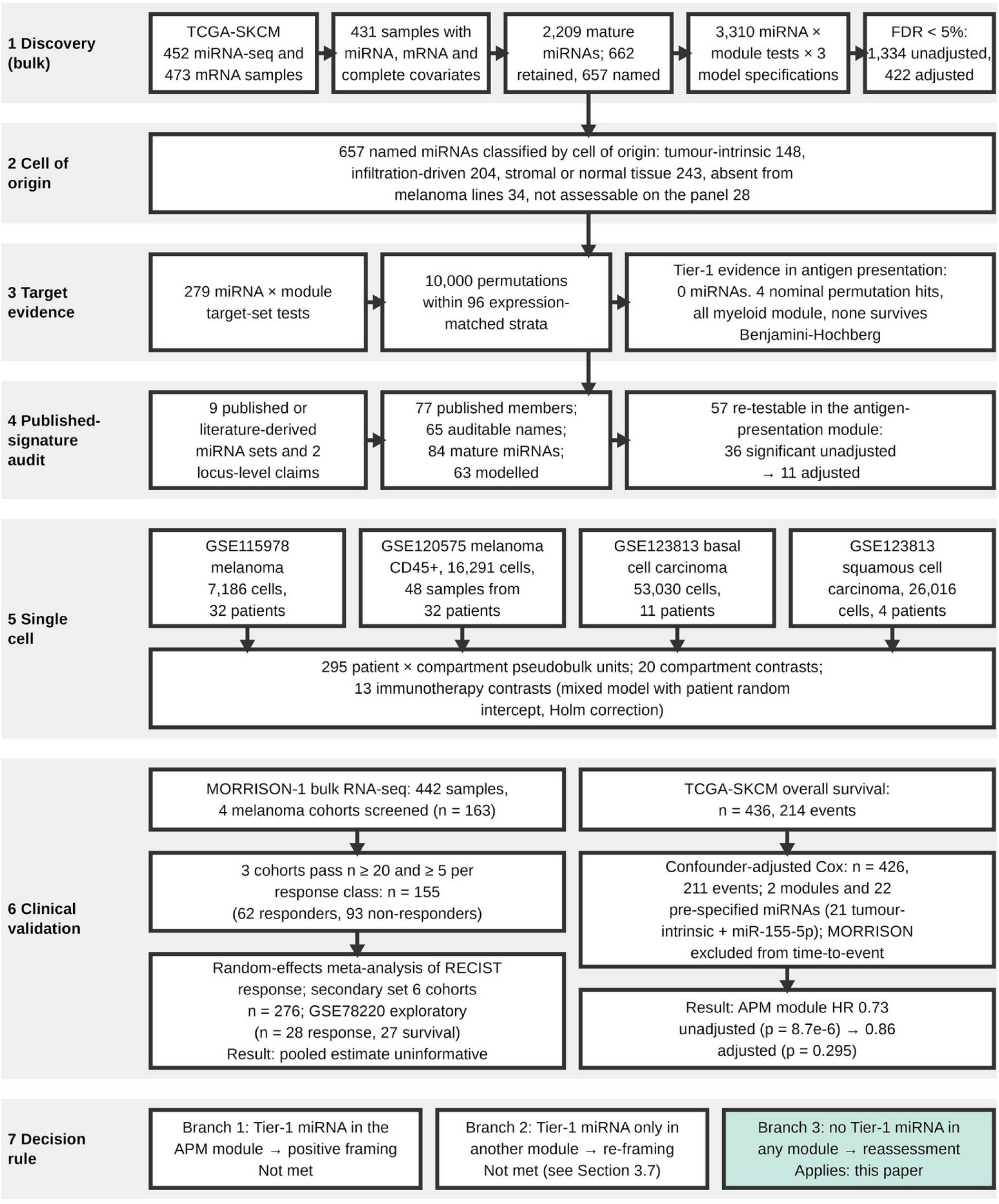
Study design, data flow and the pre-specified decision rule. The six analysis stages, with the datasets and counts entering each and the result of each stage. The bottom row shows the three branches of the decision rule fixed in the statistical analysis plan (SAP) and the branch selected (branch 3: no Tier-1 miRNA in any module). Branch 2 is marked as not met under the plan as amended (amendment 10.14, S1 Text); the Results give the outcome without that amendment.

**Fig 2.**
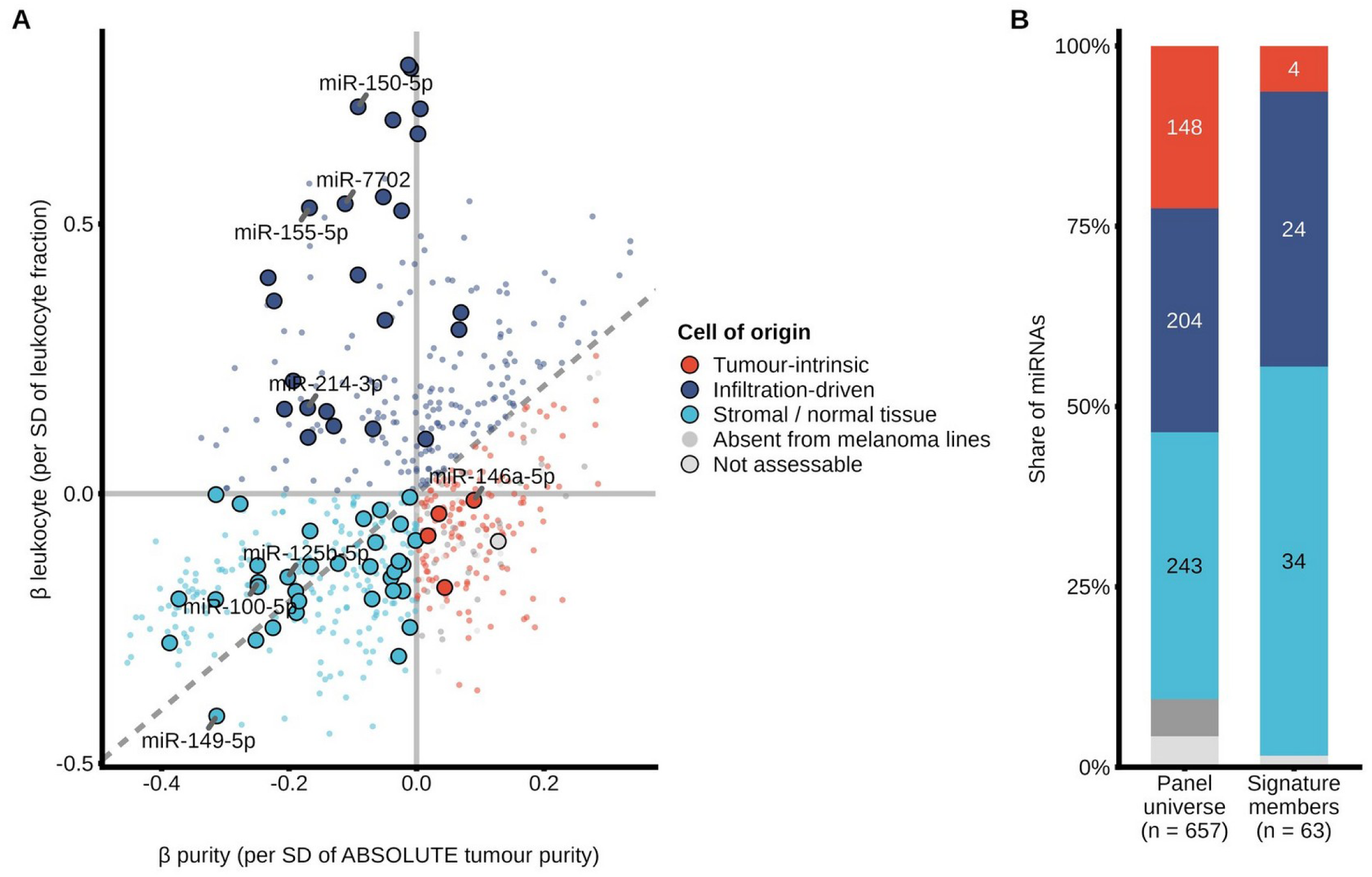
Most miRNAs detected in melanoma tissue have a non-tumour or uncertain cell of origin. (A) Coefficients of each miRNA on tumour purity and leukocyte content, coloured by cell-of-origin class; enlarged, outlined points are the 63 modelled members of published signatures. Melanoma cell-line detection and sorted-leukocyte abundance enter the classification but are not plotted. (B) Class sizes in the 657-miRNA universe and among the 63 signature members.

### Tumour purity and leukocyte content account for most miRNA–immune associations

To determine how much of the miRNA–immune signal depends on the composition of the biopsy, we first asked how much of each module score could be explained by the covariates on their own. Without any miRNA term, the covariates of the adjusted model explained 47– 84% of the variance in module scores: 77.3% for the APM module, 83.9% for interferon signalling, 74.5% for T-cell recruitment, 78.9% for immune checkpoints and 46.9% for myeloid suppression. In bulk melanoma tissue, variation in module scores is driven in large part by variation in tumour purity and leukocyte content.

We then compared the three models across the 3,310 primary tests (662 miRNAs × 5 modules). The number of associations at FDR <5% fell from 1,334 in the unadjusted model to 785 with purity and leukocyte content alone, and to 422 in the adjusted model, meaning a 68.4% net reduction (Fig 3). Following each association across models, 1,100 of the 1,334 (82.5%) were lost in the adjusted model, and 905 (67.8%) were already lost with purity and leukocyte content alone. Collinearity did not explain these losses: the median variance inflation factor of the miRNA term in the adjusted fits was 1.17.

**Fig 3.**
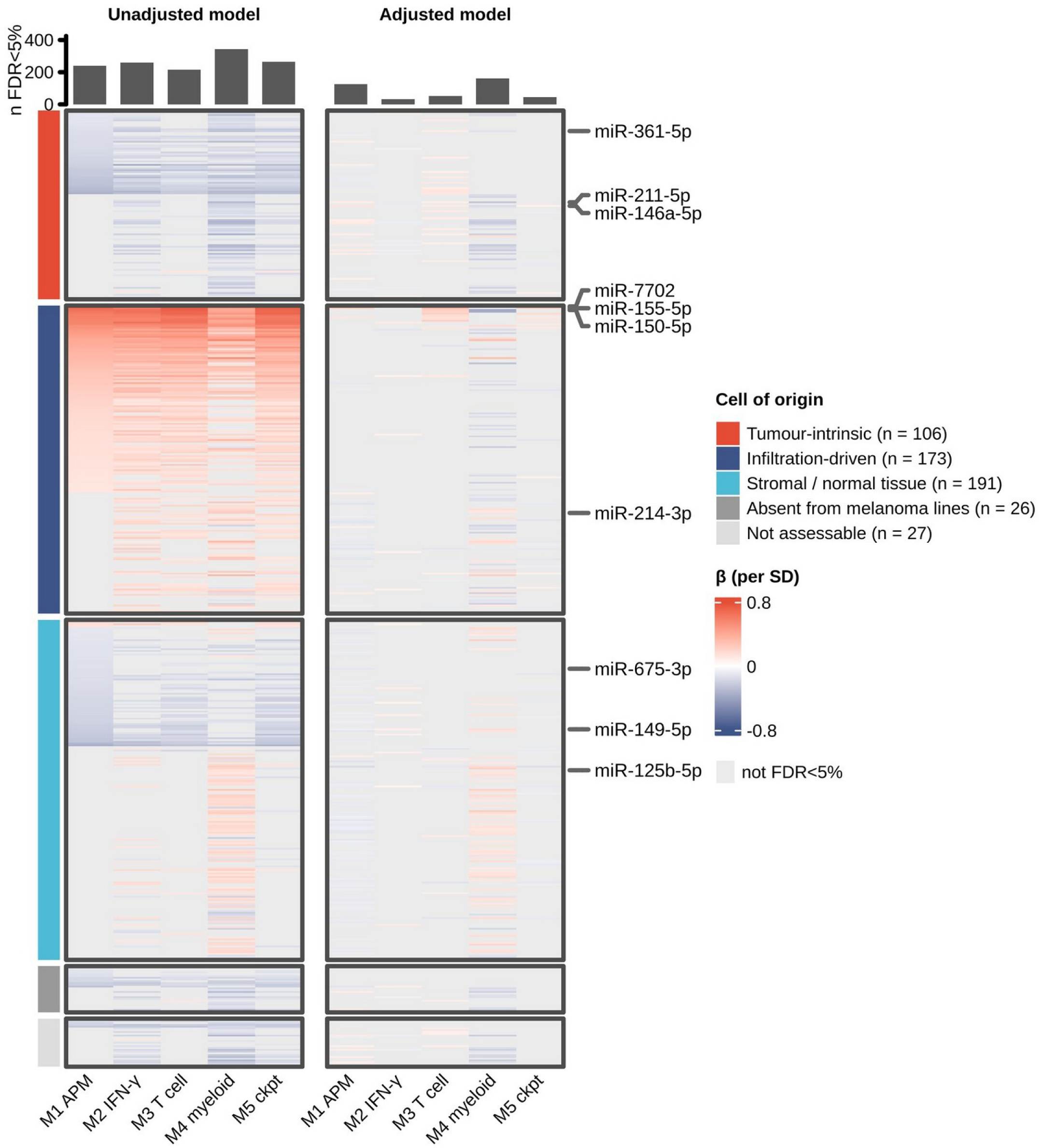
Adjustment for tumour purity and leukocyte content removes most miRNA–module associations. Standardised coefficients (β per SD) for the 523 named miRNAs that reach FDR <5% for at least one of the five primary modules in the unadjusted or the adjusted model (rows, grouped by cell-of-origin class: tumour-intrinsic n = 106, infiltration-driven n = 173, stromal or normal tissue n = 191, absent from melanoma lines n = 26, not assessable n = 27; class sizes in the full 657-miRNA universe are given in Fig 2 and the Results), in the unadjusted and adjusted models. Associations not reaching FDR <5% in the model shown are grey. Bars give the number of FDR <5% associations per module among the plotted miRNAs (1,322 unadjusted, 416 adjusted; the totals in the text, 1,334 and 422, also include the five accessions without a mature miRBase name). Selected miRNAs discussed in the text are labelled.

Attrition varied across modules. The APM module lost 85.5% of its unadjusted associations (206 of 241), interferon signalling 91.2% (239 of 262), checkpoints 92.2% (247 of 268) and T-cell recruitment 88.0% (191 of 217). Myeloid suppression, the module for which the covariates explained the least variance, showed the lowest attrition (62.7%, 217 of 346). Attrition broadly tracked the proportion of variance explained by the covariates, most clearly at the extremes of that range. Random removal of signal by adjustment would yield comparable attrition across modules; instead, attrition was greatest in the modules whose scores were most strongly explained by composition.

Adjustment also revealed associations that were not apparent in the unadjusted models. In total, 188 associations reached significance only after adjustment, 92 of them in the APM module. These emergent associations account for the discrepancy between the net reduction in significant associations (68.4%) and the proportion of unadjusted associations that was lost (82.5%). A further 101 of the 422 adjusted associations carried the opposite sign to their unadjusted estimate, and 29 of these were significant in both models. Adjustment therefore altered not only the number of miRNA–module associations, but also their identity and direction (S1 Table, sheet S1).

### Most miRNAs still associated with the APM module after adjustment are unlikely to come from melanoma cells

Adjustment removes the average effect of composition, but a miRNA that remains associated could still be made by immune or stromal cells. To ask which cell could be the source, we gave each named miRNA a cell-of-origin label. Of the 657 named miRNAs, 148 (22.5%) were labelled tumour-intrinsic, 204 infiltration-driven, 243 stromal or normal tissue, 34 absent from melanoma lines and 28 not assessable (Fig 2).

Of the 127 miRNAs associated with the APM module after adjustment, only 20 (15.7%) were labelled as tumour-intrinsic. The other 107 comprised 70 with a stromal or normal-tissue label, 27 infiltration-driven, 7 not assessable and 3 absent from melanoma lines. Adjustment did not make the cell-of-origin filter redundant: most miRNAs that remained associated with the APM module after adjustment did not carry a tumour-intrinsic label.

### Attrition of APM associations is comparable in published melanoma miRNA signatures and in other miRNAs

If cellular composition underlies the observed tissue-level correlations, miRNAs previously proposed as immune markers in melanoma should be among those most strongly affected by adjustment. We therefore re-tested nine curated sets under the same models. Throughout, the miRNAs named in a given set are referred to as its members. The nine sets contained 77 members, of which 65 were named in the accessible text; after expansion of precursor-level names, 63 unique mature miRNAs were modelled in TCGA-SKCM. Six sets had been discovered in a compartment that TCGA tumour tissue can address, and their 57 members were re-testable (Fig 4).

**Fig 4.**
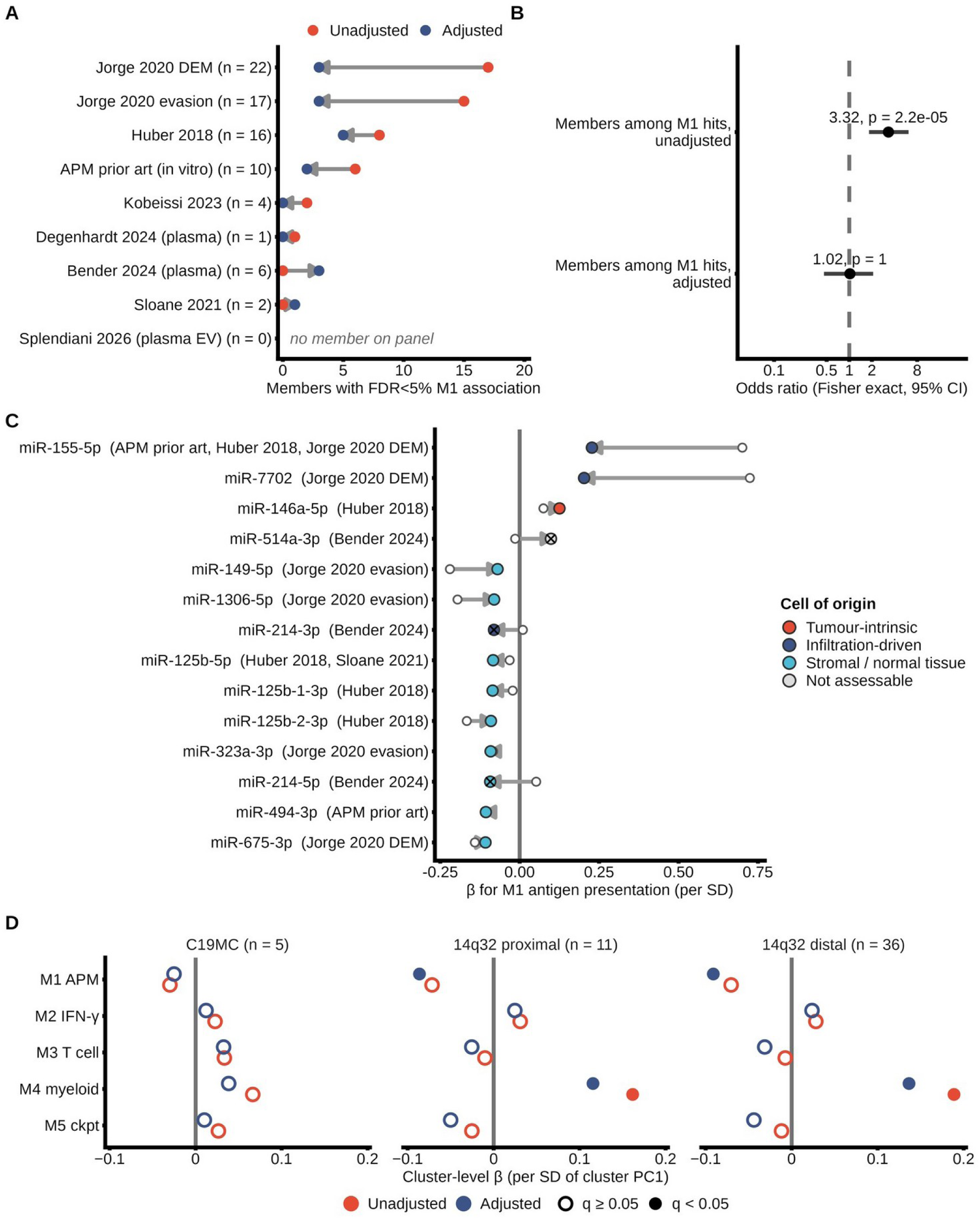
Published melanoma miRNA signatures lose their APM associations under adjustment as often as other miRNAs. (A) Per-signature APM-module hits before and after adjustment, with compartment of discovery and re-testability. (B) Enrichment of signature members among miRNAs associated with the APM module in the unadjusted and adjusted models (odds ratio, Fisher’s exact test, 95% CI). (C) Member-level APM coefficients for 14 named signature members. (D) Eigen-miRNA APM coefficients for the locus-level claims: C19MC (cluster C0617, 5 members) and the two DLK1-DIO3 clusters at 14q32 (proximal, C0353, 11 members; distal, C0355, 36 members).

Signature members were over-represented among miRNAs associated with the APM module in the unadjusted model (odds ratio 3.32, 95% CI 1.83–6.15, p = 2.2 × 10⁻⁵; 36 of 57 against 204 of 600) but not in the adjusted model (odds ratio 1.02, 95% CI 0.46–2.08, p = 1; 11 of 57). Published signatures thus behaved like any miRNA correlating with immune-gene expression in bulk tissue.

We next compared attrition (the proportion of unadjusted associations that lose significance after adjustment) between signature members and the other named miRNAs. In the APM module, 30 of the 36 set members that were significant before adjustment lost significance (83.3%), compared with 175 of 204 miRNAs not belonging to any set (85.8%); the difference was not significant (odds ratio 0.83, p = 0.797). Attrition was likewise indistinguishable between members and non-members in the interferon signalling and myeloid suppression modules (all five modules in S1 Table, sheet S7).

Finally, individual signatures differed. The myeloid-derived suppressor cell-associated set of Huber et al. [13] showed the smallest net change (8 members significant for the APM module before adjustment and 5 after), but through turnover rather than stability: only two associations persisted (miR-125b-2-3p and miR-155-5p), and three members became significant only after adjustment. One of these, miR-146a-5p, was the only tumour-intrinsic signature member among adjusted APM hits. The two signatures of Jorge et al. [12] lost 14 of 17 (82%) and 13 of 15 (87%) (S1 Table, sheets S5 and S6) of their unadjusted APM associations. Because both were discovered in TCGA-SKCM, our re-test checked their internal consistency under a different model. Their immune-evasion signature was also the published work closest to our question, since it proposed that miRNAs shape an immunosuppressive microenvironment in melanoma. The three signatures discovered in plasma or plasma extracellular vesicles [17–19] could not be re-tested in tumour tissue, and our results do not address their relevance in plasma.

### The antigen-presentation programme is higher in non-malignant cells than in malignant counterparts

The compositional account raises three testable statements about single cells: the APM programme should be stronger in non-malignant compartments than in malignant cells; a patient’s pseudobulk APM score should follow the immune-cell fraction, whereas the score of malignant cells alone should not; and the proportion of APM-low malignant cells should relate to a tumour-intrinsic programme rather than to immune content (the patient-level structure of the data is shown in S1 Fig).

Concerning the first statement, in melanoma (GSE115978), the APM score of every non-malignant compartment (except cancer-associated fibroblasts) was higher than that of malignant cells, with myeloid cells bearing the highest (difference from malignant cells β = 1.31, Holm p < 10⁻¹⁰), followed by B cells (1.08), CD8 T cells (0.81), endothelium (0.75), NK cells (0.63), CD4 T cells (0.53) and other T cells (0.48). Basal-cell carcinoma showed a similar ordering (myeloid 1.89, dendritic cells 1.66, other T cells 1.51, B cells 1.30, down to CD4 T cells 0.32), and 19 of 20 contrasts across both datasets were significant after Holm correction (Fig 5). This contrast did not depend on the eight class II genes, which professional antigen-presenting cells express constitutively: when the module was restricted to the 14 class I genes, 19 of the 20 contrasts remained significant, albeit with smaller effect sizes (melanoma myeloid cells 0.66, CD8 T cells 0.62; post hoc, S2 Fig).

**Fig 5.**
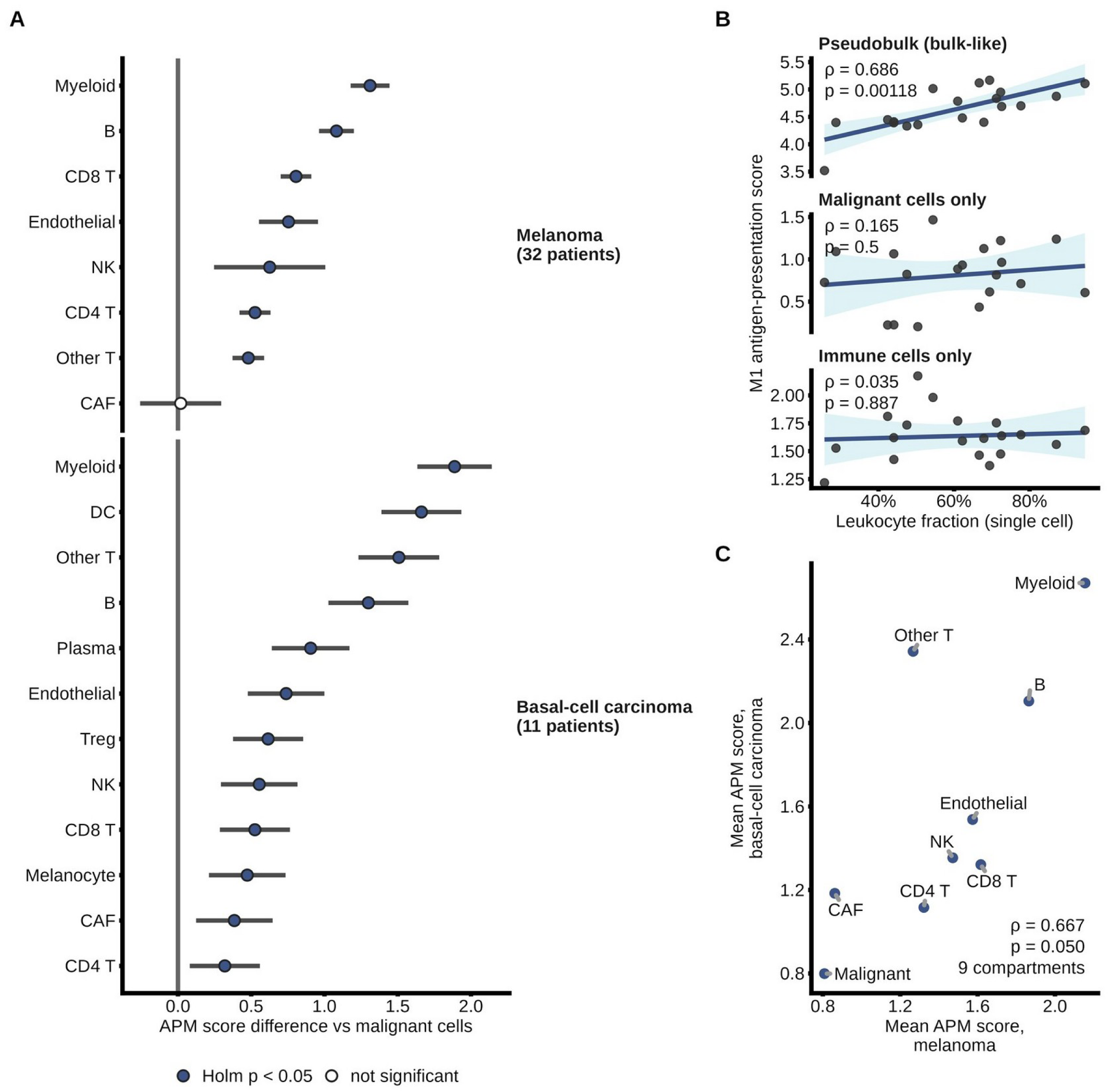
The antigen-presentation programme is higher in non-malignant than in malignant cells. (A) Patient-level APM-score contrasts of each non-malignant compartment against malignant cells in melanoma (GSE115978) and basal-cell carcinoma (GSE123813); filled symbols are significant after Holm correction. (B) Confounding test in melanoma (n = 19 patients): pseudobulk, malignant-only and immune-only APM scores against the immune-cell fraction. (C) Concordance of compartment means between melanoma and basal-cell carcinoma (9 compartments; ρ = 0.667, p = 0.050).

With regard to the second statement, in melanoma the pseudobulk APM score correlated with the immune-cell fraction (ρ = 0.69, p = 0.0012, bootstrap 95% CI 0.35–0.85, n = 19), unlike the score computed from malignant cells only (ρ = 0.16, p = 0.50) or the immune-only score (ρ = 0.04, p = 0.89). Basal-cell carcinoma showed the same pattern in 7 patients, although the pseudobulk correlation was not significant (pseudobulk ρ = 0.75, p = 0.052; malignant ρ = 0.00, p = 1.00). Two caveats apply: (i) the difference between the pseudobulk and malignant estimates did not reach significance (difference in ρ = 0.52, bootstrap p = 0.063), and (ii) the immune-cell fraction was sorted by CD45 status, so the fraction may not reflect tissue composition. The data are consistent with a bulk APM score that largely reflects immune content, but they do not establish it.

For the third statement, the fraction of APM-low malignant cells per patient was not significantly associated with the AXL programme (melanoma ρ = −0.45, p = 0.055), the melanocytic programme (ρ = −0.27, p = 0.266) or the immune-cell fraction (ρ = −0.12, p = 0.616). These correlations were computed across 19 and 7 patients.

This was the only single-cell test whose outcome varied with the expression scale (see Materials and methods). On the supplied scale, with linear-TPM pseudobulk profiles, the melanoma fraction of APM-low malignant cells was associated with the melanocytic programme (ρ = −0.55, p = 0.016), but not with the AXL programme (ρ = −0.39, p = 0.095) or the immune-cell fraction (ρ = −0.24, p = 0.315). Per-cell APM scores agreed closely across the two scales (Spearman ρ = 0.990 for GSE115978 and 0.988 for GSE120575), and the compartment contrasts, the confounding test and the treatment comparisons (S1 Table, sheet S10) were unchanged in direction and nominal significance.

### The APM score is prognostic independently of composition but not of interferon tone, and the immunotherapy cohorts are uninformative

Because none of the immunotherapy cohorts has miRNA data, this layer asked whether the APM module itself carried any clinical information. The pooled association between the APM score and best overall response was positive but not significant (odds ratio per standard deviation 2.08, 95% CI 0.61–7.10, p = 0.244), and heterogeneity dominated the estimate (I^2^ = 81.7%; Fig 6A). The myeloid module showed no association (odds ratio 1.02, p = 0.906; S1 Table, sheet S11). This is not evidence of absence, because neither positive control predicted response when pooled across the three cohorts (18-gene profile 1.98, p = 0.168; IFN tone 1.79, p = 0.270). The controls were predictive only in the Gide cohort (18-gene profile 5.64, p = 0.0024), where the APM module was also predictive (12.0, p = 0.0026); in CheckMate-038 and the Liu cohort, neither the controls nor the module predicted response. However, replication cannot be established from a single informative cohort, and the result is therefore not interpreted as validation. Sensitivity analyses restricted to cohorts with complete tumour mutational burden data, excluding patients with stable disease, and including all treatment regimens yielded the same pattern of results (S1 Table, sheet S11).

**Fig 6.**
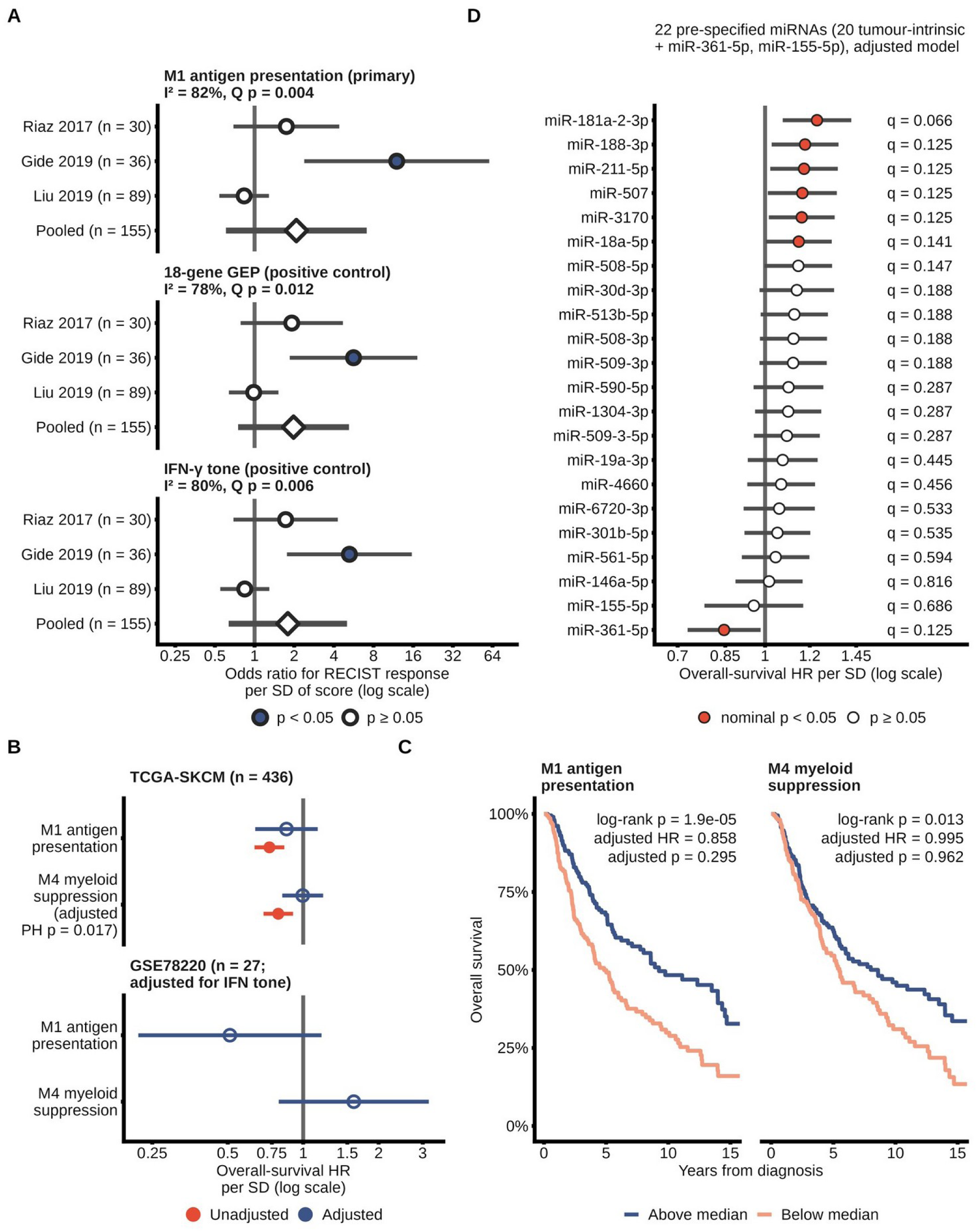
The APM score is prognostic independently of composition but not of interferon tone. The immunotherapy cohorts are uninformative. (A) Per-cohort and pooled odds ratios per standard deviation for best overall response under the primary specification (Riaz 2017 is the CheckMate-038 cohort; I² and the Cochran Q p value are given above each panel), for the APM module and the two positive controls (18-gene profile and IFN tone); the myeloid module and the sensitivity specifications are in S1 Table, sheet S11. (B) Cox hazard ratios for overall survival before and after adjustment in TCGA-SKCM (the specification without interferon tone is in S2 Fig) (n = 436 unadjusted, 426 adjusted) and GSE78220 (n = 27, adjusted for IFN tone only). (C) Unadjusted Kaplan–Meier curves by module score. (D) Adjusted hazard ratios, with Benjamini–Hochberg q values, for the 22-miRNA family defined in Materials and methods (the 20 tumour-intrinsic miRNAs associated with the APM module after adjustment, plus miR-155-5p and miR-361-5p).

Survival gave a clearer answer. In TCGA-SKCM, a higher APM score was associated with longer overall survival without adjustment (hazard ratio 0.73 per standard deviation, 95% CI 0.64–0.84, p = 8.7 × 10⁻⁶, n = 436, 214 deaths) and after adjustment for purity and leukocyte content alone (0.73, 0.60–0.88) or together with age, sex and stage (0.69, 0.57–0.83, p = 1.2 × 10⁻⁴; post hoc), but not once interferon tone was added (0.86, 0.64–1.14, p = 0.295, n = 426, 211 deaths; S2 Fig). The prognostic information in the APM score is therefore shared with interferon tone (Spearman ρ = 0.87), not with leukocyte content, and the class I and class II sub-scores behaved alike. The myeloid module, in contrast, lost its association with composition and clinical covariates alone (0.80, p = 0.00091 unadjusted; 0.87, p = 0.124), although its adjusted models violated the proportional-hazards assumption (Schoenfeld test, p ≤ 0.030), so its hazard ratios are averages over follow-up. Of the 22 miRNAs tested, 7 reached nominal significance and none survived correction (smallest q = 0.066, miR-181a-2-3p). The literature-nominated miR-155-5p [37] and miR-146a-5p, one of the 20 tumour-intrinsic APM candidates, showed no association (p = 0.655 and p = 0.816), and miR-361-5p had a hazard ratio of 0.85 (p = 0.028, q = 0.125) (Fig 6B–6D).

### No miRNA meets the pre-specified criteria for a tumour-cell regulator

The analysis plan required a candidate to combine an adjusted association, a tumour-intrinsic label, target-level evidence and clinical support (see Materials and methods). Of the 279 miRNA-by-module target-set tests that could be run, 40 were in the APM module. Four tests passed the permutation criterion at the nominal 5% level, fewer than the 14.0 expected by chance (exact binomial lower-tail p = 0.0015), and none survived correction (minimum q = 0.391, miR-150-5p in the myeloid-suppression module). The test also had limited power by design: the median target set contained a single gene, and the mean half-width of the 95% null interval for a size-matched random set was 0.193, whereas the largest adjusted APM target-set coefficient was 0.150 in magnitude.

The closest miRNA, miR-361-5p, in the myeloid-suppression module, had a tumour-intrinsic label and a two-gene target set (*IL10*, *VEGFA*; target-set coefficient −0.182, p = 0.00069; permutation p = 0.045, q = 0.882). All in all, no miRNA met all criteria in any of the five modules, and neither the immunotherapy nor the survival analysis replicated the module, so the plan’s null branch applied (Fig 1).

Without the correction added by amendment (see Materials and methods), miR-361-5p would have met criteria (i)–(v), and its status would depend on whether the survival criterion is read at the nominal level (p = 0.028) or after correction across the 22 miRNAs (q = 0.125); under the nominal reading, the plan would have re-framed the study around the myeloid module. We report the candidate in full so that readers can apply either reading. The correction was specified after the target-level results were known but before any clinical model was fitted. The candidate is one of only four nominal permutation passes (14 expected by chance), it rests on a two-gene target set, and no miRNA in the APM module passed even at the nominal level.

### Adjustment increases sensitivity and acts selectively on immune outcomes

We tested whether adjustment removes true signal along with confounding in post hoc analyses. Adjustment made the grid more sensitive (Figs 7A and 7B): the median standard error fell from 0.047 to 0.027, and the median coefficient detectable with 80% power fell from 0.150 to 0.098. In simulations on the observed design (a known coefficient added to the observed module score; 120 miRNAs and 200 replicates per value), the adjusted model reached 96% power at a true coefficient of 0.15, against 71% for the unadjusted model, and the false-positive rate at the grid threshold was 0.0052 (adjusted) versus 0.379 (unadjusted). The 1,100 lost associations were not due to imprecision: 94.4% of them were estimated more precisely after adjustment, and their coefficients shrank by a median factor of 5.7. The myeloid module was the exception to the gain in sensitivity, as its detectable coefficient did not improve beyond composition-only adjustment (0.133 composition-only, 0.148 adjusted).

**Fig 7.**
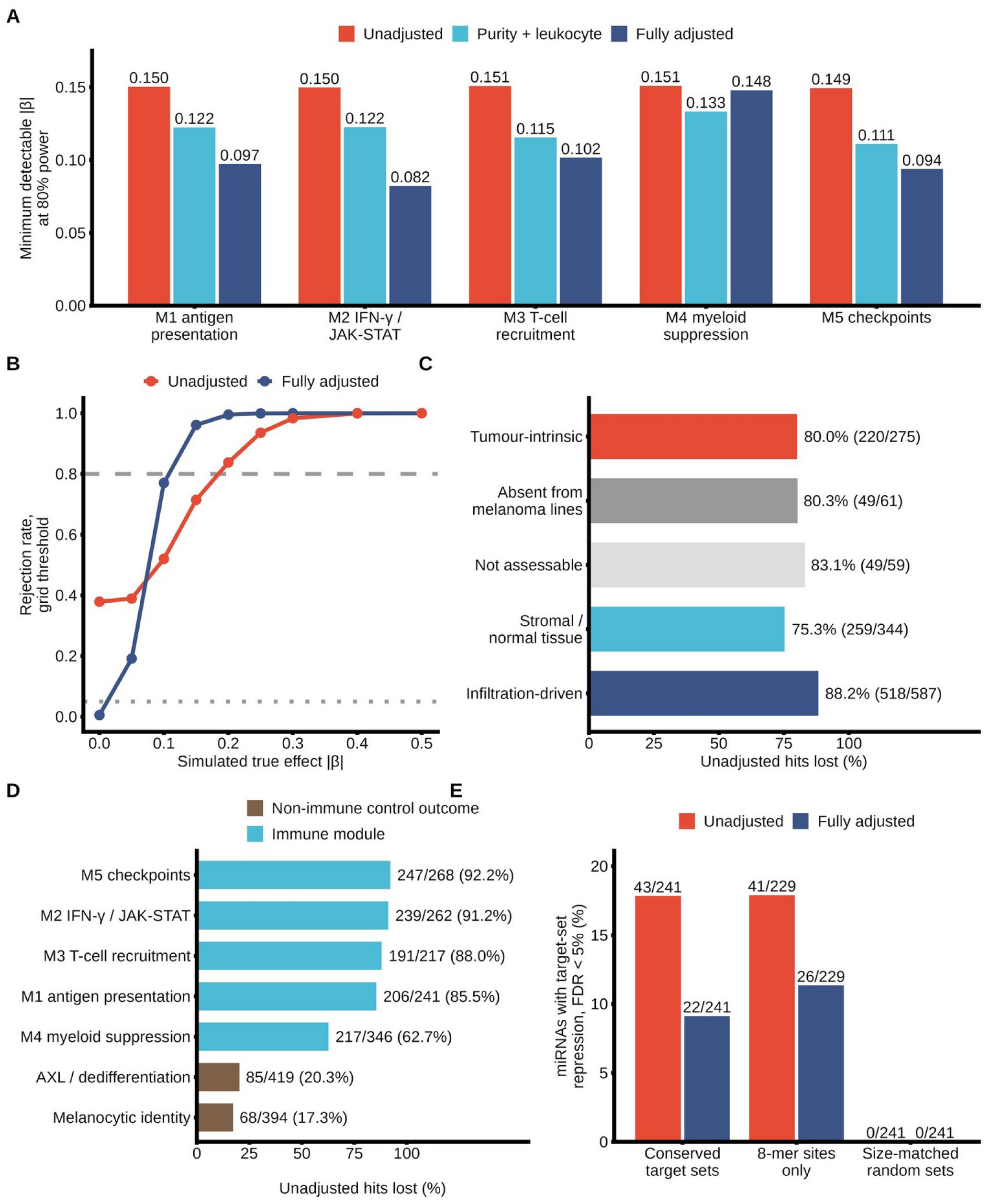
Adjustment increases sensitivity and acts selectively on immune outcomes (post hoc). Adjustment is not followed by target-level evidence of repression. (A) Median detectable coefficient at 80% power for each module under the unadjusted, composition-only and adjusted specifications, at the effective grid threshold. (B) Simulated rejection rate against the true coefficient for the unadjusted and adjusted models on the observed design, with the grid threshold applied. (C) Attrition of significant associations by cell-of-origin class; labels give the percentage and the associations lost out of those significant before adjustment. (D) Attrition of the two non-immune control outcomes against the five immune modules; labels give the associations lost out of those significant before adjustment. (E) Fraction of tested miRNAs (n = 241 for all conserved targets, 229 for the 8mer subset) whose predicted target set is repressed at q ≤ 0.05, by set class and model, against size-matched random sets. Every panel is post hoc.

Moreover, since attrition was similar across cell-of-origin classes, it cannot be used to classify individual miRNAs as confounded (Fig 7C). Tumour-intrinsic miRNAs lost 80.0% of their associations (220 of 275), against 75.3% to 88.2% in the other classes (tumour-intrinsic against the rest, odds ratio 0.81, p = 0.247); a trend across classes ordered by expected leukocyte content was detectable but small (p = 0.0085). Adjustment removed associations across the whole grid, not selectively those of infiltration-driven miRNAs. However, it was selective by outcome (Fig 7D). For two non-immune control outcomes, a melanocytic differentiation programme and an AXL programme, the covariates explained 16.7% and 24.0% of the variance, and only 17.3% and 20.3% of associations were lost, against 62.7% to 92.2% for the immune modules. For miR-211-5p, the strongest correlate of the melanocytic score (β = 0.777), the APM association was absent before adjustment (β = 0.004, p = 0.940) and present after it (β = 0.083, q = 0.0085).

### APM associations that survive adjustment are not supported by target-level evidence of repression

Two genomic loci gained an APM association only after adjustment, and we examined, post hoc, both at locus level (49 genomic clusters, each summarised by its first principal component, the eigen-miRNA; S1 Table, sheet S8). The *DLK1*–*DIO3* imprinted region at 14q32.31 spans two of these clusters, with 36 and 11 mature members. The larger cluster had no significant APM association before adjustment (eigen-miRNA coefficient −0.070, p = 0.120) and a negative one after it (−0.091, p = 0.00027; q = 0.003 with correction across all 49 clusters). Its positive association with myeloid suppression was present in both models (adjusted 0.136, q = 0.007). The negative APM association was maintained across the nine covariate models: −0.070 unadjusted, −0.172 composition-only, −0.091 adjusted (q = 0.0015 across the two clusters and five modules), −0.130 with ESTIMATE tumour content [38] and −0.070 with added CIBERSORT LM22 components [33]; the smaller cluster behaved the same way (S3A Fig). The change in coefficient decomposes exactly into paths through purity and leukocyte content: −0.0704 = −0.1716 + 0.0353 (purity path) + 0.0659 (leukocyte path), where each path is the product of the covariate’s coefficient for the module and its association with the cluster score (S3B Fig). However, all 47 mature members of the two clusters (36 + 11) had negative adjusted APM estimates, 38 of them at FDR <5%, and all carried the stromal or normal-tissue label (S3C Fig), which suggests that the locus marks a compartment other than the tumour cell.

The miR-506∼514 cluster at Xq27.3, several members of which carried a tumour-intrinsic label, likewise acquired an APM association only after adjustment. In the sub-cluster comprising miR-507, miR-508-3p/-5p and miR-513a-3p/-5p, the estimate shifted from a small, non-significant negative value (−0.021, p = 0.666) to a positive one (0.093, q = 0.002), and the three remaining Xq27.3 sub-clusters showed the same shift (0.087 to 0.091, q ≤ 0.005). The cluster’s negative association with the myeloid suppression module was present before adjustment and persisted after it (−0.212, q = 1.8 × 10⁻⁵).

Of note, six of the 20 tumour-intrinsic APM candidates belong to this cluster and therefore do not constitute independent observations. The positive sign of their coefficients is in the opposite direction to that expected under repression of the APM, and is consistent with an effect of tumour differentiation state: all six were strongly associated with the melanocytic programme after adjustment (coefficients 0.47 to 0.59), as was miR-211-5p. The chromosome 19 miRNA cluster (C19MC), previously reported to reduce T-cell killing of melanoma cells [11], was not associated with the APM module in either model (adjusted p = 0.284).

If the surviving associations reflected repression of the APM, miRNAs with larger APM coefficients would be expected to show stronger repression of their predicted targets. This was not observed (Fig 7E). In competitive gene-set tests of predicted targets conducted across the transcriptome, 22 of 241 miRNAs tested showed repression of their target sets at FDR < 5%, compared with 0 of 241 size-matched random sets. For the APM module, however, target-level evidence was inversely related to the absolute magnitude of the APM coefficient (ρ = −0.41), positively related to miRNA abundance (ρ = 0.40) and no more frequent among the APM associations surviving adjustment than expected by chance (odds ratio 0.90, p = 1). The strongest target-level signal was that of miR-155-5p, an infiltration-driven miRNA that carried the largest adjusted APM coefficient in the grid (0.228, positive).

### Sensitivity, restriction and replication analyses support the compositional account

The cell-of-origin label rests on cell-line and sorted-leukocyte data. We therefore compared it, post hoc, with an external reference constructed from the TCGA pan-cancer miRNA matrix [39], using uveal melanoma as the melanocytic pole, acute myeloid leukaemia and diffuse large B-cell lymphoma as leukocyte poles and solid normal tissue as the normal pole (S3D Fig). Tumour-intrinsic miRNAs separated from the remainder on the external melanocytic-minus-normal contrast (area under the curve 0.758, 95% CI 0.709–0.803), but separated only weakly on the melanocytic-minus-leukocyte contrast (0.558, 0.496–0.617 with the acute myeloid leukaemia pole; 0.649, 0.585–0.708 with the lymphoma pole). All 47 members of the two 14q32 clusters had a negative external melanocytic-minus-normal contrast; miR-211-5p was absent from the reference. Leave-one-criterion-out variants of the label retained between 97 and 430 miRNAs against 148 for the label as defined.

Sensitivity to unmeasured confounding was assessed with E-values (S4A Fig). The E-value, the minimum strength of association that an unmeasured confounder would need with both the miRNA and the module in order to explain away an estimate [40], had a median of 1.63 across the 20 tumour-intrinsic APM associations (range 1.55 to 1.86). For comparison, the E-value equivalent of the leukocyte term already in the model was 4.26 for the APM module. Only one association exceeded that benchmark: miR-211-5p against the melanocytic score (6.49).

Restriction gave estimates that do not depend on a linear composition term (S4B and S4C Figs). Within the central quarter of leukocyte content (n = 107), where the APM score was only weakly and not significantly coupled to leukocyte content (ρ = 0.19, p = 0.055), covariate-free estimates agreed better with the full-cohort adjusted grid (ρ = 0.547 over all tests) than with the unadjusted grid (ρ = 0.311), at a cost of statistical power.

The same pattern appeared in milder form in a second tumour type (S4D and S4E Figs). In TCGA lung adenocarcinoma (LUAD; 454 samples, 512 miRNAs), the same modules and covariates reduced 1,019 unadjusted associations to 500, a loss of 72.1% against 82.5% in melanoma (odds ratio for retention, melanoma against LUAD, 0.55, p = 2.8 × 10⁻⁹). Across modules and cohorts, the net reduction in significant associations tracked the variance explained by the covariates (ρ = 0.648, p = 0.043, n = 10 module–cohort pairs).

Splitting the APM score did not alter attrition: 87.3% of associations with the 14 class I genes and 87.7% with the 8 class II genes were lost after adjustment, against 85.5% for the full score. Of the 20 tumour-intrinsic candidates, 11 remained significant for class I and 3 for class II; the six Xq27.3 members gave the largest class I coefficients (0.12–0.14) and no class II association (post hoc; S2 Fig; S1 Table, sheets S49–S52).

## Discussion

The proposal that miRNAs repress antigen presentation within melanoma cells carries three implications: a reversible cause of immune escape, a tractable therapeutic target and a candidate biomarker of resistance to checkpoint blockade. The evidence for this in patients rests largely on correlations measured in bulk biopsies. We therefore asked how much of it would survive once the cellular composition of the biopsy was taken into account. Most of it did not. Of the miRNA–immune associations that were significant without adjustment, 82.5% were lost when tumour purity, leukocyte content and clinical covariates were modelled; most miRNAs that remained associated with the APM module were unlikely to be made by melanoma cells; and no miRNA met the pre-specified criteria for a tumour-cell regulator in any of the five modules (APM, interferon-γ and JAK–STAT signalling, T-cell recruitment, myeloid suppression and checkpoints).

A simple model accounts for these results. The APM programme is expressed more strongly by immune cells than by melanoma cells (Fig 5), so the APM score of a biopsy rises with its leukocyte content. Any miRNA whose abundance also depends on leukocyte content, either because leukocytes synthesise it or because it is produced by tumour cells and diluted by leukocytes, will then correlate with the APM score without any regulatory link between the two. The model predicts what we observed: attrition was greatest in the modules that the covariates explained best, published signatures lost their APM associations at the same rate as other miRNAs, and, post hoc, a second tumour type showed the same pattern in milder form, with attrition again tracking the variance the covariates explained. The compositional account predicts that the size of this bias depends on how much leukocyte content varies between biopsies and how much of a module’s variance it explains, rather than on mean infiltration; tumours with uniformly scarce leukocytes should show less confounding of immune modules, which our data cannot test. Survival was the exception: the prognostic value of the APM score survived adjustment for composition and was lost only with interferon tone (see Results), which composition alone does not explain.

Three implications follow from these findings. First, for the miRNA-immunology literature in skin cancer, the weakness lies in the analysis design rather than in particular miRNAs. In the APM module, signature members and other miRNAs lost significance at a similar rate (83.3% and 85.8%), and in two modules signature members were the more robust (S1 Table, sheet S7); a shared design produced a shared vulnerability. The same design underlies a wider class of bulk-tissue immune signatures in cutaneous melanoma built from mRNAs [41–44]. These signatures may be valid as measures of immune content, but attributing their signal to tumour-cell biology raises the same problem. Tumour purity and leukocyte content, or their expression-based estimates [32,33], can be obtained for most bulk cohorts, although estimated covariates cannot remove confounding completely (S4A–S4C Figs). Adjustment also works in the other direction: 188 associations appeared only after adjustment, and the 14q32 and Xq27.3 clusters were associated with the APM module only once composition was modelled. An unadjusted analysis is therefore not a conservative choice.

Second, these results do not exclude miRNA-mediated regulation of antigen presentation in melanoma cells as shown in reporter and protein-level experiments on *TAP1* and tapasin in melanoma lines [8–10]. However, our analysis addresses whether unadjusted correlation in bulk tissue is evidence for it. It is not. Among tumour-intrinsic miRNAs, miR-361-5p came closest to the expected pattern, combining a tumour-intrinsic label with a target set in the myeloid-suppression module, but it did not meet the permutation criterion after correction. Because that requirement was added after the target-level results were available, the candidate is reported in full (see Results). The tumour-intrinsic APM candidates that remained associated after adjustment include six members of a single X-linked cluster and miR-211-5p, and the positive sign of their coefficients fits tumour differentiation state better than repression of the APM.

Third, the requirements for a positive claim are specific. To establish that a miRNA constrains antigen presentation in a skin tumour, a study needs (i) measurements of the miRNA and of the APM readout in the compartment where it is claimed to act, (ii) adjustment for composition when tissue-level data are used, and (iii) a target-level test with power matched to the modest effect of one miRNA on one site [45]. Our permutation criterion did not meet the last requirement for the APM module (see Results).

One objection to this approach is that adjustment simply costs statistical power. The post hoc analyses argue against it: the adjusted model detected smaller coefficients and controlled false positives where the unadjusted model did not, and the associations that were lost disappeared because their point estimates shrank, not because their precision fell.

These analyses nonetheless fall short of two stronger claims. They do not establish that any individual association removed by adjustment was a composition artefact, since attrition was close to uniform across cell-of-origin classes and target-level evidence did not follow the surviving coefficients. Nor do they establish that the surviving associations are genuine: a confounder considerably weaker than the leukocyte term already included in the model would suffice to overturn the surviving tumour-intrinsic APM associations. The unadjusted model is therefore unreliable, and the adjusted grid a better starting point, though not necessarily a correct one.

Several limitations bound these claims. The analysis is in silico, based on public data, and includes no experimental validation.

The data impose three constraints. The ICB cohorts do not measure miRNA and therefore address the module rather than individual miRNAs; the pooled analysis is uninformative rather than negative, as the positive controls did not pool. The single-cell layer rests on 19 and 7 patients, on an immune-cell fraction derived from CD45-sorted cells, and on the original authors’ annotation of malignant cells. The cell-of-origin label is a plausibility filter built on a NanoString panel and is sensitive to its construction.

Residual confounding may act in either direction. Purity and leukocyte content are estimates, so unmeasured composition would leave the adjusted grid optimistic. Adjustment for interferon tone may err the other way: antigen presentation is interferon-inducible within the tumour cell, so adjustment could remove genuine tumour-intrinsic variation, which is why the composition-only model is also reported. Adjustment for leukocyte content carries the same risk. Where regulation occurs inside the tumour cell, leukocyte content is a confounder; but if a tumour-cell miRNA, or antigen presentation itself, altered leukocyte recruitment, the component of the effect transmitted through recruitment would be removed by adjustment, in the grid and, in principle, in the survival models; in our data, adding leukocyte content did not change the hazard ratio of the APM score (see Results). Adjusted estimates are therefore associations at fixed composition rather than total effects, and cross-sectional data cannot distinguish the two.

Three further limitations concern inference and procedure. The target-level test lacked power to detect the modest effect of one miRNA on one site, so its negative result constrains what can be claimed but does not exclude the existence of a regulator. The replication changed tumour type and quantification pipeline simultaneously, although within melanoma the two quantifications gave almost identical estimates (Spearman ρ = 0.999; S1 Table, sheet S47); the non-melanoma skin cancers enter only through the single-cell layer.

## Conclusion

In cutaneous melanoma, most miRNA–immune associations in bulk tissue, including those with the antigen-presentation programme, follow the immune-cell content of the biopsy rather than miRNA activity in tumour cells. Under our pre-specified analysis plan no miRNA met the criteria for a tumour-cell regulator in any module, published signatures lost their APM associations under adjustment at a rate similar to other miRNAs, and adjustment also revealed associations that the unadjusted model concealed. Tumour-cell control of antigen presentation by miRNAs therefore remains an open question in patients rather than a refuted one. Compartment-resolved measurements, composition-adjusted analyses and adequately powered target-level tests can answer it, and the reference set provided here can help the prioritization of candidates to test.

## Materials and methods

### Ethics statement

The study used only publicly available, de-identified human data and followed the principles of the Declaration of Helsinki. The original studies obtained ethical approval and informed consent from their participants, and this secondary analysis of de-identified public data required no further approval or consent. No new human material was collected.

### Study design and data

This is a retrospective in silico analysis of public, de-identified human data (Fig 1), with TCGA-SKCM serving as the discovery cohort [39,46]. We rebuilt mature miRNA quantification from 452 isoform-level files, obtaining 2,209 mature species annotated against miRBase 22 [47]. Gene expression was available for 473 samples as transcripts per million (TPM), a unit that corrects read counts for gene length and sequencing depth. Covariates were ABSOLUTE tumour purity [28], leukocyte content estimated from DNA methylation [27], age, sex, cancer stage, sample type and plate. The analysis set comprised 431 patients with miRNA data, mRNA data and complete covariates.

To locate the APM programme at the cellular resolution, we used four skin-cancer single-cell datasets deposited in the Gene Expression Omnibus (GEO) [48], which were identified by their GEO series accession numbers: GSE115978 (melanoma; 7,186 cells from 32 patients) [49]; GSE120575 (melanoma under ICB; 16,291 CD45-positive cells in 48 samples from 32 patients) [50]; and the basal-cell and squamous-cell carcinoma arms of GSE123813 (53,030 cells from 11 patients and 26,016 T cells from 4 patients, respectively) [51]. Keratinocyte cancers were included because checkpoint blockade is considered standard treatment for their advanced forms [52,53].

Since none of the ICB cohorts has miRNA data, these analyses tested the immune modules rather than individual miRNAs. We used the MORRISON-1 harmonised resource (163 patients with cutaneous melanoma, baseline anti-PD-1 biopsies from four trials) [54–58] and, as an exploratory cohort, GSE78220 (28 anti-PD-1 biopsies with response data, 27 of them pre-treatment with survival data) [59]. For cell-of-origin labelling we used two references: NanoString miRNA profiles of melanoma cell lines from the Cancer Cell Line Encyclopedia (CCLE) [60] and small-RNA sequencing of six sorted leukocyte populations (GSE100467) [61].

### Gene modules and statistical models

We fixed five immune modules before analysis, with the APM module (M1) as the primary endpoint. M1 comprised 22 genes, 14 of the class I pathway (*HLA-A*, *HLA-B*, *HLA-C*, *B2M*, *TAP1*, *TAP2*, *TAPBP*, *PSMB8*, *PSMB9*, *NLRC5*, *ERAP1*, *CALR*, *CANX*, *PDIA3*) and 8 of the class II pathway (*HLA-DRA*, *HLA-DRB1*, *HLA-DPA1*, *HLA-DPB1*, *HLA-DMA*, *HLA-DMB*, *CD74*, *CIITA*). The other four modules were interferon-γ and JAK–STAT signalling (M2; *IFNGR1*, *IFNGR2*, *JAK1*, *JAK2*, *STAT1*, *IRF1*, *SOCS1*), T-cell recruitment (M3; *CXCL9*, *CXCL10*, *CXCL11*, *CCL5*, *CXCL13*, *CD8A*, *GZMA*, *GZMB*, *PRF1*), myeloid suppression (M4; *CSF1*, *CSF1R*, *CD163*, *MRC1*, *IL10*, *ARG1*, *VEGFA*, *S100A8*, *S100A9*, *PTGS2*) and co-inhibitory immune checkpoints (M5; *CD274*, *PDCD1LG2*, *CTLA4*, *LAG3*, *HAVCR2*, *TIGIT*, *IDO1*). The class I and class II subsets of M1 were defined in advance and analysed post hoc (see Materials and methods). As positive controls we used the 18-gene T-cell-inflamed profile [62] and an interferon-tone score built from an interferon-γ response set after removing every module gene (172 genes); the same score also served as a covariate. Module scores were calculated per sample with gene set variation analysis (GSVA) [63] on log2(TPM + 1) values. We included miRNAs detected at > 1 read per million (RPM) in ≥ 25% of samples (662 of 2,209). Five of these had a miRBase accession but no mature name in the annotation supplied with the GDC files and could not be matched to published names; the cell-of-origin and audit analyses therefore covered the 657 named miRNAs, while the discovery grid and its correction included all 662 miRNAs. For each miRNA and module we fitted three ordinary least squares models with heteroscedasticity-consistent (HC3) standard errors, with the standardised module score as the outcome and the standardised log2(RPM + 1) miRNA as the predictor: unadjusted (no covariates); composition-only (tumour purity and leukocyte content); and adjusted (purity, leukocyte content, interferon (IFN) tone, age, sex, stage, sample type and plate). We corrected the 3,310 tests (662 miRNAs × 5 modules) together by Benjamini–Hochberg within each model [64] and called associations significant at a false discovery rate (FDR) < 5%. An association found significant in the unadjusted model but not in the adjusted model was called “lost”, one significant only in the adjusted model “emergent”, and the proportion of unadjusted associations lost was called “attrition”. Analyses used Python and R [65] with limma and edgeR [66,67]. Analysis code was written and run with the assistance of a generative AI research agent (see Use of generative AI tools, below) and was checked by the authors.

### Cell of origin and target-level evidence

We assigned one of five cell-of-origin labels to each miRNA (tumour-intrinsic, infiltration-driven, stromal or normal tissue, absent from melanoma lines, or not assessable on the panel) from three lines of evidence: detection in CCLE melanoma lines, abundance in sorted leukocyte populations, and the miRNA’s own association with tumour purity and leukocyte content. A miRNA was labelled tumour-intrinsic if it was detected at ≥ 30 normalised counts in at least half of the 50 CCLE melanoma lines, its purity coefficient was positive and larger than its leukocyte coefficient. Because the CCLE panel resolves miRNAs only at the precursor and family levels, the label is a filter on plausibility, not a measurement of cellular origin (Fig 2).

A miRNA was considered a tumour-cell regulator of a module (Tier 1) if it met these six criteria: (i) a significant association with the module in the adjusted model (FDR <5%); (ii) a tumour-intrinsic label; (iii) target evidence in a gene of that module, either a validated interaction with strong experimental support (reporter assay or western blot) in miRTarBase or TarBase, retrieved through multiMiR [68–70], or a conserved TargetScan 8.0 7mer or 8mer site with context++ percentile ≥ 50 [71]; (iv) anti-correlation with its own target set in the adjusted model; (v) persistence of that anti-correlation against a 10,000-permutation null of size- and expression-matched random gene sets, after Benjamini–Hochberg correction over all target-set tests; and (vi) clinical support, either by replication of direction with pooled p < 0.05 in the ICB meta-analysis or by a significant association with overall survival in the adjusted TCGA Cox model. Our analysis plan was ambiguous on whether criterion (iii) required both kinds of target evidence, therefore we accepted either. The correction in criterion (v) was added by amendment (see Materials and methods). Separately, and post hoc, we summarised each genomic miRNA cluster by its first principal component (eigen-miRNA) and tested it in the unadjusted and adjusted models; this locus-level analysis does not enter the Tier-1 rule.

### Audit of published signatures

To interrogate whether published miRNA signatures resist adjustment better or worse than miRNAs in general, we curated nine melanoma miRNA sets: eight published signatures from seven studies and one set that we assembled from miRNAs with reporter or protein-level evidence of repressing an APM gene (S1 Table, sheets S5 and S6). The audit protocol was written into the analysis plan before any audit statistic was read. A miRNA entered a set only if it was named explicitly in the publication or its abstract; membership was never inferred from figures or citing reviews. Member names were resolved to mature miRBase miRNAs, with precursor-level names expanded to every mature product, and matched against the 657 named miRNAs; names with no counterpart were listed as unresolved. We recorded the compartment in which each signature was discovered and flagged those discovered in plasma or extracellular vesicles as not re-testable in tumour tissue. One screened study was excluded because its signature was based on mRNA [72]. A signature that did not replicate was reported as not reproduced under this model.

### Single-cell localisation

We derived three tests from the premise that, if the bulk associations are compositional, the APM programme should be expressed mainly outside the malignant cell. The first compared the APM score between non-malignant compartments and malignant cells. The second correlated the patient-level pseudobulk APM score, and the APM score of malignant cells alone, with the immune-cell fraction of the sample (immune cells over all annotated cells). The third related the proportion of APM-low malignant cells (those below the within-dataset lower quartile of the malignant-cell APM score) to the immune-cell fraction and to two tumour-intrinsic programmes scored on malignant-cell pseudobulk: the AXL dedifferentiation programme (AXL, *WNT5A*, *EGFR*, *NGFR*, *JUN*, *SERPINE1*) and the melanocytic programme (*MITF*, *TYR*, *DCT*, *PMEL*, *MLANA*, *SOX10*, *TYRP1*).

Each cell was scored for each module as the mean expression of the module genes minus the cell’s mean expression across all genes, on log2(x + 1)-transformed values, where x was the raw count supplied for the basal-cell and squamous-cell carcinoma arms of GSE123813. The two melanoma matrices were supplied already on a logarithmic scale (log2(TPM/10 + 1) for GSE115978; log2(TPM + 1) for GSE120575), so the frozen pipeline applied log2(x + 1) to values that were already logarithmic, and the GSE115978 pseudobulk profiles summed logarithmic values rather than linear TPM. We report the frozen results and, as a declared post hoc check, the results on the supplied scale. Compartments followed the original authors’ annotations; malignant cells were identified or supported by inferred copy-number profiles in GSE115978 [49] and GSE123813 [51], whereas GSE120575 contains only CD45-positive immune cells [50]. A pseudobulk profile is the sum of expression over the cells of one patient, or of one patient and compartment; we normalised each profile to counts per million and applied the same score. Because cells from one patient are not independent, we analysed patients rather than cells [73,74]. Compartment contrasts used a linear mixed model of patient-level compartment means, with malignant cells as reference and a patient random intercept, fitted with statsmodels [75]. The second and third tests used Spearman correlation with 10,000 bootstrap resamples over patients, and the second also bootstrapped the difference between the pseudobulk and malignant-cell correlations. Where treatment annotation was available, pre- and on-treatment samples were compared with paired Wilcoxon signed-rank tests, and responders with non-responders in pre-treatment samples with Mann–Whitney tests (results in S1 Table, sheet S10). P values were corrected within each family of tests with Holm’s method [76]. Patient-compartment units with fewer than 10 cells were excluded, leaving 19 of 32 melanoma and 7 of 11 basal-cell carcinoma patients with at least 10 malignant and 10 immune cells for the second and third tests. For display only, a UMAP of GSE115978 was computed with SCANPY [77]: 2,000 highly variable genes on the supplied log2(TPM/10 + 1) values, scaling, 30 principal components and 15 nearest neighbours (random seed 20260818); for GSE123813 we used the coordinates published by the original authors (S1 Fig).

### ICB response and survival

Because the ICB cohorts lack miRNA data, we tested whether the immune modules themselves predict response. The endpoint was best overall response (complete or partial versus stable or progressive disease) in baseline cutaneous melanoma samples from anti-PD-1-treated patients. Three MORRISON-1 cohorts met the inclusion rule of at least 20 patients and at least 5 per response class: CheckMate-038, Gide and Liu (n = 155, 62 responders). Module scores, computed by single-sample gene set enrichment analysis on per-cohort log counts per million, were tested by logistic regression adjusted for previous treatment and pooled by DerSimonian–Laird random effects [78,79]. We tested M1 and M4, the module of the closest candidate, miR-361-5p, with the 18-gene T-cell-inflamed profile and IFN tone as positive controls; if neither control predicted response, the cohorts were considered uninformative. Tumour mutational burden and tumour site, missing for entire cohorts, entered only a sensitivity analysis. All these choices were fixed in the analysis plan before any ICB model was fitted.

Overall survival was analysed in TCGA-SKCM (436 patients and 214 deaths unadjusted; 426 and 211 adjusted) and, as an exploratory cohort, in GSE78220 (27 patients, 12 deaths). Cox models were adjusted for purity, leukocyte content, IFN tone, age, sex and stage (IFN tone only in GSE78220). Proportional hazards were tested with Schoenfeld residuals [80], and models were fitted with lifelines [81]. We tested M1, M4 and 22 miRNAs declared in advance (the 20 tumour-intrinsic APM-associated miRNAs, miR-361-5p, and miR-155-5p, which regulates tapasin in melanoma cells [10]). Benjamini–Hochberg correction was applied across the miRNAs. MORRISON-1 data set could not be used for survival because it does not record whether patients without an observed death were censored, which a survival model requires. The survival analyses are reported following the REMARK recommendations for prognostic marker studies [82].

### Analysis plan and post hoc analyses

We wrote a statistical analysis plan (S1 Text) before computing any miRNA-to-module or miRNA-to-outcome association. The plan fixed the primary endpoint, the covariates, the multiplicity correction and the Tier-1 criteria. It also set out a decision rule specifying in advance how each possible outcome would be reported (Fig 1): a Tier-1 miRNA in the APM module, a Tier-1 miRNA in another module only, or no Tier-1 miRNA in any module. For the last of these, the plan specified publication as a reassessment under a pre-assigned title; the present title is a shortened form of that title, chosen once the results were known. Four amendments, to the IFN tone covariate and to the ICB analysis, were made before the models concerned were fitted. A fifth added the correction in criterion (v); it was recorded after the target-level results were known but before any ICB or survival model was fitted, and its consequence was reported in the Results. All deviations are listed with their reasons in S1 Text.

After the decision rule had been resolved, we ran nine further analyses, labelled post hoc throughout: a signal-recovery calibration, in which a known coefficient was added to the observed module scores to check that adjustment does not remove a true signal; a fate table classifying every test as retained, lost or emergent across models; non-immune control outcomes (melanocytic and AXL programmes); a competitive test of whether each miRNA’s predicted targets are more negatively associated with it than other genes are; re-specification of the 14q32 locus under nine covariate models, with an exact decomposition of the change in coefficient into paths through purity and leukocyte content; E-values for unmeasured confounding; restriction to narrow bands of leukocyte content, which relaxes the assumption of a linear composition effect; external concordance of the cell-of-origin label with a reference built from the TCGA pan-cancer miRNA matrix [39]; and replication in TCGA lung adenocarcinoma. Multiplicity was handled within each analysis and not across the block, so no post hoc p value is confirmatory. We also refitted the survival models without IFN tone and split the APM module into its 14 class I and 8 class II genes, repeating the grid, the survival models and the single-cell compartment contrasts for each sub-score. These analyses are post hoc.

### Use of generative AI tools

Generative AI was used in the preparation of this work. Biomni (Phylo; https://phylo.bio; no version number is available), an AI research agent, was used to write and run analysis code and to check the consistency of numbers between text, figures and tables. Claude (Anthropic; models Claude Sonnet 5.5 and Claude Opus 5.5) was used to edit the text for length and clarity. The authors reviewed and verified all analyses, outputs and text and take full responsibility for the content.

### Data and code availability

All data analysed are publicly available. TCGA-SKCM data were obtained from the NCI Genomic Data Commons. Single-cell datasets are in the Gene Expression Omnibus (GEO) under accessions GSE115978, GSE120575 and GSE123813, and the bulk ICB validation cohort under GSE78220. The MORRISON-1 harmonised resource is available from its published repository. Cell-line miRNA profiles are from the Cancer Cell Line Encyclopedia and sorted-leukocyte miRNA profiles from GEO accession GSE100467. The TCGA-LUAD cohort and the pan-cancer miRNA matrix used in the declared post hoc programme are from the same public repositories. Analysis code, the frozen statistical analysis plan with its freeze manifests (versions 1.3 to 1.8, with SHA-256 sidecars) and every intermediate table required to regenerate the figures are available at Zenodo (https://doi.org/10.5281/zenodo.24154973); the analysis plan is also provided as S1 Text.

## Supporting information

**S1 Fig. Orientation maps of the two skin-cancer single-cell datasets used to localise the antigen-presentation programme (descriptive).** (A, B) Cutaneous melanoma (GSE115978; 7,186 cells from 32 patients). (A) UMAP coloured by the original authors’ cell-type annotation; numbers of cells are in parentheses. (B) The same projection coloured by the per-cell APM score, the mean expression of the 22 APM genes minus the mean expression of all genes in the cell, on the supplied log2(TPM/10 + 1) scale. Malignant cells form separate, patient-specific islands, whereas immune cells from different patients mix. (C, D) Basal-cell carcinoma (GSE123813; 53,030 cells from 11 patients, before and after anti-PD-1). (C) UMAP coordinates as published by the original authors, coloured by their annotation. (D) The per-cell APM score, computed as in (B) on log2(count + 1). Cells were sorted on CD45 and CD3 before sequencing, so the proportions of each type reflect the sorting and not the composition of the tissue. In the patient-level contrasts (Fig 5A), malignant cells scored lower than every non-malignant compartment, significantly so in 19 of the 20 contrasts (the exception was cancer-associated fibroblasts in melanoma, which did not differ from malignant cells; per-cell medians 1.82 and 1.93). For illustration, the median per-cell score of malignant cells was 1.93 in melanoma against 5.60 for myeloid cells, and 0.78 in basal-cell carcinoma against 2.62. Colour scales are clipped at the 1st and 99th percentiles. Because cells from one patient are not independent, all tests of this contrast use patient-level values (Fig 5). These panels are descriptive and support no statistical test.

**S2 Fig. Survival without interferon tone, and class I and class II components of the APM score (post hoc).** (A) Hazard ratios per standard deviation (95% CI) for overall survival in TCGA-SKCM under four nested specifications: unadjusted (n = 436, 214 deaths); purity and leukocyte content; plus age, sex and stage; and the primary specification, which adds interferon tone (adjusted models, n = 426, 211 deaths). (B) Number of miRNAs associated with each score at FDR < 5% before and after adjustment, and the percentage lost; each sub-score was substituted for the APM module in the five-module correction. (C) Adjusted coefficients of the 20 tumour-intrinsic APM candidates for the full score and each sub-score; asterisks mark q < 0.05. (D, E) Difference from malignant cells in mixed models with a random intercept for patient, using patient × compartment means (≥10 cells), for melanoma (GSE115978) and basal-cell carcinoma (GSE123813); asterisks mark Holm-adjusted p < 0.05. Source data are in S1 Table, sheets S49 (A), S50 (B), S51 (C) and S52 (D, E). All panels are post hoc.

**S3 Fig. Post hoc re-specification of the 14q32 (*DLK1*–*DIO3*) locus.** (A) Coefficient of the locus eigen-miRNA on the antigen-presentation (M1) module, with 95% confidence interval, for the proximal (11 mature miRNAs) and distal (36 mature miRNAs) clusters under nine covariate specifications. (B) Exact decomposition of each unadjusted coefficient (diamond) into the composition-adjusted coefficient (purity and leukocyte content only), a path through tumour purity and a path through leukocyte content, shown as signed stacked bars, for the antigen-presentation and myeloid-suppression modules. (C) Fully adjusted coefficient on the antigen-presentation module for each of the 47 mature members of the two clusters (36 + 11), coloured by q ≤ 0.05 (38 of 47). (D) External melanocytic-minus-leukocyte abundance contrast (log2) for locus members against the rest of the matched panel; the area under the curve and its p value are shown in the panel (an AUC below 0.5 means lower relative abundance in melanocytic cells). All panels are post hoc.

**S4 Fig. Post hoc sensitivity, restriction and cross-cohort replication.** (A) E-values (risk-ratio scale) for the associations that survive adjustment, the anchor associations and the survival models (dark blue), the non-immune positive control (teal), and, as a benchmark, the strength of the composition signals already measured in the data (red). Bars show the point E-value; ticks mark the E-value for the confidence limit where available. (B) Spearman correlation between each module score and leukocyte content in the full cohort (n = 431), the interquartile band of leukocyte content (n = 215) and its central quarter (n = 107). (C) Rank concordance (Spearman ρ) of covariate-free estimates within each band with the full-cohort unadjusted and fully adjusted grids. (D) Net reduction in the number of significant associations (FDR < 5%) relative to the unadjusted model, 1 − adjusted/unadjusted, by cohort and specification. SKCM primary is the discovery quantification; SKCM and LUAD pan-cancer are the harmonised pan-cancer quantification used for replication. This quantity differs from the per-association loss given in the text (82.5% in melanoma, 72.1% in lung adenocarcinoma), which counts associations significant before adjustment that are no longer significant after it. (E) Net reduction against the module variance explained by the covariate block, per module and cohort (pan-cancer quantification); dashed line, least-squares fit; Spearman ρ = 0.648, p = 0.043, n = 10. All panels are post hoc.

**S1 Table. Supplementary tables S1–S52 (single Excel workbook, one sheet per table, plus an index sheet).** The sheets are cited in the text as S1 Table, sheet S1 to sheet S52. From the pre-specified analysis: S1 full discovery grid, unadjusted and adjusted, all miRNA-by-module tests; S2 cell-of-origin labels for all retained mature miRNAs; S3 APM-associated miRNAs with cell-of-origin labels; S4 target-set evidence with permutation results, all modules; S5 published-signature audit at member level; S6 per-signature summary; S7 adjustment attrition by module, signature members against the rest of the grid; S8 locus-level cluster analysis (post hoc); S9 single-cell compartment contrasts; S10 single-cell ICB response and timepoint comparisons; S11 ICB meta-analysis across all specifications; S12 Cox models for the modules and the miRNA family; S13 per-cohort ICB effects; S14 sensitivity analyses of the discovery grid; S15 single-cell test of the compositional prediction; S16 reference-list mapping from bibliography key to final number and DOI. From the declared post hoc programme: S17 minimum detectable effect by module and specification; S18 simulated power and type-1 error; S19 per-association decomposition of loss of significance; S20 paired fate of every primary test; S21 attrition by cell-of-origin class; S22 non-immune control outcome grid; S23 attrition of control against immune outcomes; S24 competitive target-set tests; S25 target-set test summary; S26 14q32 cluster estimates across nine specifications; S27 exact two-path bias decomposition; S28 14q32 member-level estimates; S29 E-values for the survival models; S30 E-values for surviving associations and anchors; S31 measured-covariate and observed-bias context values; S32 restriction bands; S33 restriction concordance; S34 residual leukocyte coupling by band; S35 external concordance summary; S36 external concordance discrimination; S37 cell-of-origin crosstabulation against the external reference; S38 leave-one-criterion-out variants of the label; S39 anchor miRNAs with internal and external values; S40 internal-to-external matched pairs; S41 external pan-cancer reference values; S42 replication attrition by cohort and specification; S43 replication fate counts; S44 replication attrition by melanoma cell-of-origin class; S45 replication attrition tests; S46 cross-cohort coefficient concordance; S47 platform bridge between the two melanoma quantifications; S48 attrition against covariate-block variance explained, by module and cohort; S49 Cox models for overall survival with and without interferon tone for the APM score, its class I and class II components and the myeloid module; S50 adjustment attrition of the discovery grid for the class I and class II sub-scores; S51 the 20 tumour-intrinsic candidates against the APM score and its sub-scores; S52 single-cell compartment contrasts for the APM score and its sub-scores. Reference numbers in sheet S16 follow an earlier numbering of the bibliography; the DOI column identifies each reference.

**S1 Text. Statistical analysis plan, version 1.8 (frozen).** Includes all protocol deviations, the amendment declaring the post hoc programme and the embedded version-1.6 freeze manifest; the manifests for versions 1.3 to 1.8 with their SHA-256 sidecars are deposited with the code at Zenodo.

**S1 Data. Full post hoc estimate grid for the restriction analysis.** Compressed tab-separated file (S1_Data_restriction_grid.tsv).

**S2 Data. Full post hoc estimate grids for the replication analysis.** Compressed tab-separated file (S2_Data_replication_grids.tsv).

## Notes

### Competing Interest Statement

The authors have declared no competing interest.

